# Data Leakage and Evaluation Bias in Protein Function Prediction with Protein Language Models

**DOI:** 10.64898/2026.12.18.775253

**Authors:** Hibiki Nishiwaki, Limsoon Wong

**Affiliations:** National University of Singapore, School of Computing, 13 Computing Drive, Singapore 117417

## Abstract

Protein language models (PLMs) have been widely reported to outperform traditional alignment-based methods for protein function prediction, even for sequences in the “twilight zone” of low sequence identity. However, these claims rest on evaluation protocols that may systematically inflate performance through two mechanisms: multi-label bias in the F1-score and data leakage from pretraining corpora. Recent work has begun to quantify leakage in property prediction and protein–protein interaction tasks, but its consequences for protein function prediction remain under-examined. We conducted a controlled reevaluation using single-domain proteins from the COG 2024 database, the Hit@k metric, and explicit stratification by sequence identity to both the training set and the PLM pretraining corpus (UniRef90). In this setting, a simple cosine-similarity model using ProteinBERT embeddings underperformed relative to the alignment-based tool DIAMOND for twilight-zone proteins. Moreover, both methods exhibited degraded performance on proteins with low identity to the pretraining set—a finding that complicates the interpretation of PLM gains as evidence of learned biological principles rather than memorization. A follow-up analysis revealed an additional, unrecognised limitation: PLM-based classifiers suffer a marked performance drop on short proteins that alignment tools do not share. These results suggest that existing function-prediction benchmarks may overstate the robustness of PLM-based methods and highlight the need for single-label, leakage-aware, and length-stratified evaluation protocols.

## 1. Introduction

PLMs such as ProteinBERT (Brandes et al., 2022), ESM-2 (Lin et al., 2023), and the ProtTrans family (Elnaggar et al., 2022) are now standard tools for predicting protein function. Several studies report that these models outperform alignment-based methods like BLAST (Altschul et al., 1990) and DIAMOND (Buchfink et al., 2021), even when query sequences share little identity with known proteins—the so-called twilight zone (Rost, 1999; Littmann et al., 2021; Zhu et al., 2022; Yuan et al., 2023). These results have encouraged many researchers to treat PLM embeddings as a replacement for sequence alignment.

But there are two problems with how these models are typically evaluated. First, most studies use the maximum F1-score (Fmax), calculated per protein in multi-label settings (Jiang et al., 2016; Zhou et al., 2019). Because the F1-score depends on the number of labels a protein has, the metric itself can shift with label count. A model can look better simply because it is tested on proteins with many labels, not because it predicts more accurately.

Second, PLMs are pretrained on large databases such as UniProtKB and UniRef90 (Brandes et al., 2022; UniProt Consortium, 2025). These same databases feed into the evaluation sets used for benchmarking. If a test protein is similar to something the model saw during pretraining, the model may do well for the wrong reason, viz. memorization rather than generalization.

This leakage issue is no longer purely hypothetical. Hermann et al. (2024) showed that naive train-test splits for protein thermostability prediction inflate measured performance by an average of 11.1% compared with pretraining-aware splits that filter out sequences similar to the pretraining corpus. Szymborski et al. (2026) have since shown that similar leakage plagues protein–protein interaction benchmarks using pretrained language models. These studies establish that pretraining overlap can distort downstream evaluation.

Yet the consequences for protein function prediction—the task most commonly cited to justify PLM adoption—have not been directly tested. Existing leakage studies focus on property regression (thermostability) or interaction inference, where the downstream task differs in both data structure and evaluation logic. Function prediction is typically framed as multi-label classification, uses Fmax as its headline metric, and makes strong claims about twilight-zone robustness. It is therefore unclear whether the leakage effects observed in other domains translate to this setting, or whether they are compounded by the additional bias introduced by multi-label evaluation.

We designed an experiment to strip away these confounders. We used only single-domain proteins (exactly one family label each), measured performance with Hit@k (which does not depend on label count), and split the test set by sequence identity to both the training data and the pretraining data. Under these conditions, we asked whether a simple PLM-based classifier still beats an alignment-based method, and whether leakage from the pretraining corpus explains any advantage it retains.

## 2. Methods

### 2.1 Dataset

We used COG 2024, which assigns proteins to orthologous families based on shared ancestry (Galperin et al., 2024). Because most COG proteins carry only one family label, we avoid the multi-label bias that plagues GO-based benchmarks. We kept proteins between 100 and 1,022 residues long and kept only families with at least 100 members. We then split the data 2:1 into training and test sets, preserving the within-family ratio.

### 2.2 Measuring Data Leakage

For each test protein, we computed the maximum sequence identity to:

L_train_: the training set, and

L_pretrain_: the UniRef90 release from November 2019, which approximates the ProteinBERT pretraining corpus (Brandes et al., 2022). ProteinBERT was trained on UniRef90, a non-redundant subset of UniProtKB that is updated every two to three months; the exact release used for pretraining is not publicly documented. We selected the November 2019 release because it contained roughly 106 million sequences, matching the reported size of the pretraining corpus, and its date was closer to the model’s publication around 2021 than other releases of comparable size.

We used DIAMOND (very-sensitive mode, E-value ≤ 10, minimum alignment length 100) for these alignments (Buchfink et al., 2021). We then placed each test protein into a 5 × 5 grid based on 20% similarity intervals of L_train_ and L_pretrain_.

### 2.3 Models

PLM: For each candidate family, we took the maximum cosine similarity between the test protein’s ProteinBERT embedding and the embeddings of training proteins in that family.

DIA: For each candidate family, we took the maximum DIAMOND sequence identity to any training protein in that family (alignment length ≥ 100).

Both models rank families by score; we report whether the true label appears in the top k.

We chose cosine similarity on raw embeddings for three reasons. First, it is a standard baseline in the PLM literature (e.g., goPredSim by Littmann et al., 2021) and isolates the quality of the embedding itself, without the confounding of fine-tuned classifiers or task-specific architectures. Second, it produces a ranking directly comparable to DIAMOND’s ranking by sequence identity, allowing a clean comparison of the two information sources—embedding space versus alignment space—under the same protocol. Third, a similarity-based approach, when used with a filtering threshold, naturally supports open-world prediction. Unlike a closed-world classifier trained on a fixed set of families, which forces every query into one of the training classes, a ranking method can accommodate proteins from novel or unseen families without arbitrary misclassification. More sophisticated downstream models might improve absolute performance on closed benchmarks, but they would introduce additional training procedures and hyperparameters that obscure whether gains come from the embedding or from the classifier, and they sacrifice the ability to recognize out-of-distribution queries.

### 2.4 Evaluation Metric

We used Hit@k, the fraction of test proteins whose true family appears among the top k predictions. Unlike F1, this metric does not change with the number of labels per protein.

We note that Hit@k assumes the true family is present in the candidate pool; for proteins from genuinely novel families, the model is forced to make incorrect predictions without any mechanism for abstention. In our closed-world setup this is not an issue, because every test family is represented in the training set. In a deployed open-world setting, a confidence threshold would be needed to avoid spurious predictions on out-of-distribution queries.

## 3. Results

### 3.1 Where the Test Proteins Fall

Most test proteins had higher identity to the pretraining set than to the training set (Table 1). This is expected—UniRef90 is larger than our training split—but it also means most proteins had some pretraining overlap.

**Table 1.**
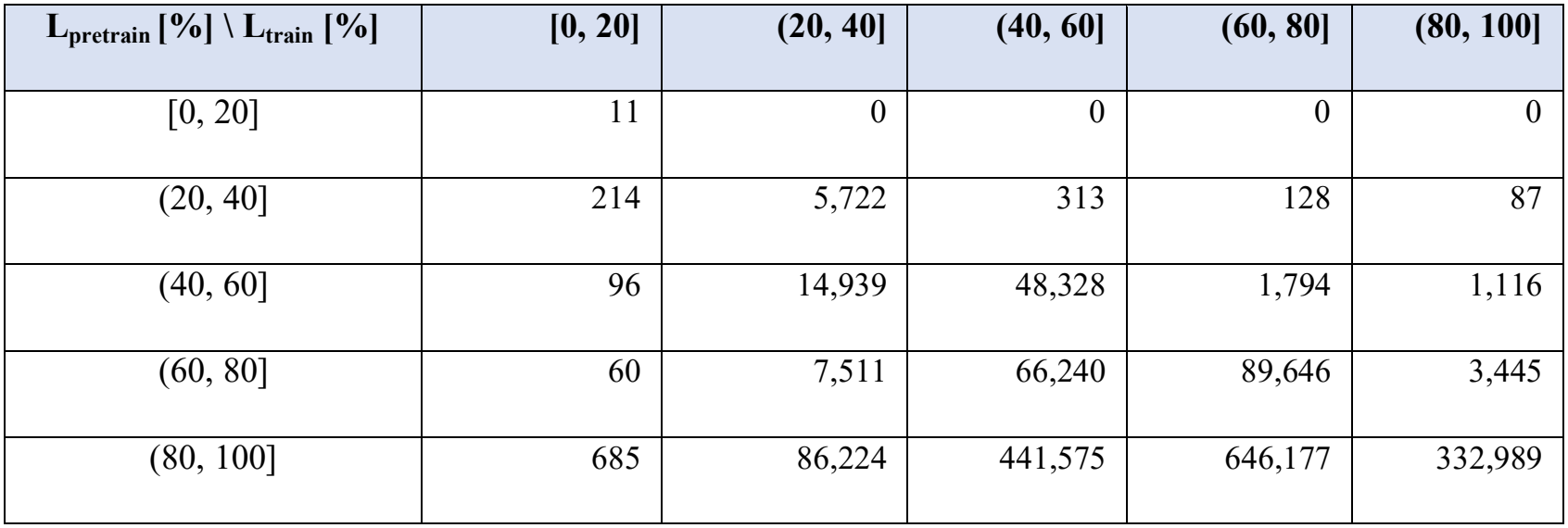
Number of test proteins in each bin of maximum DIAMOND identity to the pretraining set L_pretrain_ and to the training set L_train_.

### 3.2 Twilight-Zone Performance

For proteins with low sequence identity to the training set (L_train_ ≤ 60%), the PLM model generally underperformed DIAMOND in Hit@1 (Table 2). An exception was the [0,20%] L_train_ bin, which consisted primarily of proteins for which DIAMOND found no hits in the training set. These proteins were assigned a sequence identity of 0%. Because DIAMOND cannot make predictions without a hit, its Hit@1 was necessarily 0 in this bin, whereas the PLM could still produce a ranking. However, the PLM’s apparent advantage in this bin likely reflects information leakage (99% of proteins in the [0,20%] L_train_ bin have similar sequences in L_pretrain_), rather than superior generalization to distant proteins. Furthermore, this bin was relatively small compared with the other L_train_ bins (Table 1). We thus focus our comparison on proteins with L_train_ > 20%.

**Table 2.** Hit@1 for the ProteinBERT cosine-similarity model (PLM) and DIAMOND (DIA) across bins of L_pretrain_ and L_train_; each cell reports PLM / DIA.

| **L<sub>pretrain</sub> [%] \ L<sub>train</sub> [%]** | **[0, 20]** | **(20, 40]** | **(40, 60]** | **(60, 80]** | **(80, 100]** |
|---|---|---|---|---|---|
| (20, 40] | 0.27 / 0.00 | 0.51 / 0.68 | 0.74 / 0.89 | 0.85 / 0.91 | 0.90 / 0.98 |
| (40, 60] | 0.34 / 0.00 | 0.65 / 0.79 | 0.85 / 0.93 | 0.92 / 0.95 | 0.94 / 0.97 |
| (60, 80] | 0.40 / 0.00 | 0.65 / 0.78 | 0.90 / 0.94 | 0.96 / 0.98 | 0.97 / 0.99 |
| (80, 100] | 0.33 / 0.00 | 0.64 / 0.78 | 0.89 / 0.94 | 0.98 / 0.98 | 0.99 / 0.99 |

Notably, in the twilight zone (20% < L_train_ ≤ 40%), the PLM achieved Hit@1 rates of only 0.51– 0.65, compared with 0.67–0.79 for DIAMOND. Thus, even at low sequence identity, DIAMOND consistently outperformed the PLM. This finding challenges the commonly held assumption that embedding-based similarity is inherently more robust than sequence-based similarity in the twilight zone (Baodu & Cheng, 2024; Brandes et al., 2022; Elnaggar et al., 2022; Littmann et al., 2021; Yuan et al., 2023; Zhu et al., 2022).

At Hit@3, the gap narrowed but did not close (Table 3). In the (20, 40%] L_train_ bin, PLM Hit@3 was 0.70–0.81 whereas DIAMOND reached 0.86–0.93, and DIAMOND remained ahead in every bin. PLM embeddings do contain useful signal, but they need more guesses to find the right answer.

**Table 3.** Hit@3 for the ProteinBERT cosine-similarity model (PLM) and DIAMOND (DIA) across bins of L_pretrain_ and L_train_; each cell reports PLM / DIA.

| **L<sub>pretrain</sub> [%] \ L<sub>train</sub> [%]** | **[0, 20]** | **(20, 40]** | **(40, 60]** | **(60, 80]** | **(80, 100]** |
|---|---|---|---|---|---|
| (20, 40] | 0.36 / 0.00 | 0.69 / 0.87 | 0.88 / 0.95 | 0.91 / 0.95 | 0.94 / 0.99 |
| (40, 60] | 0.39 / 0.00 | 0.81 / 0.93 | 0.94 / 0.98 | 0.97 / 0.99 | 0.97 / 1.00 |
| (60, 80] | 0.50 / 0.00 | 0.81 / 0.92 | 0.96 / 0.99 | 0.99 / 1.00 | 0.98 / 1.00 |
| (80, 100] | 0.46 / 0.00 | 0.81 / 0.92 | 0.96 / 0.99 | 0.99 / 1.00 | 1.00 / 1.00 |

### 3.3 The Pretraining-Set Effect

Within any fixed L_train_ column, performance declined as L_pretrain_ decreased below 40%. For example, in the L_train_ (40, 60] bin, PLM Hit@1 fell from 0.85 to 0.74 as L_pretrain_ moved from (40, 60] to (20, 40%]. DIAMOND fell similarly from 0.92 to 0.86. The decline in DIAMOND’s performance shows that proteins with low pretraining similarity are intrinsically harder to classify, independently of any pretraining leakage. However, the relative performance of the two methods is revealing. The PLM advantage disappears in the low L_pretrain_ regime. That is, despite its exposure to extensive pretraining data, ProteinBERT does not outperform DIAMOND when test proteins have low similarity to both the training set and the pretraining corpus.

This pattern suggests that pretraining exposure is a key factor underlying the apparent advantage of PLMs. Where pretraining similarity is high, the PLM performs relatively better; where it is low, its advantage disappears. These results raise serious questions about whether reported PLM superiority in low-homology regimes reflects genuine generalisation or, at least in part, homology to proteins encountered during pretraining.

### 3.4 Sequence Length as an Unrecognised Confounder

In a follow-up analysis we examined whether sequence length modulates the relative performance of the two methods in the twilight zone, i.e., L_train_ ≤ 40%. Stratifying the test set by sequence length revealed a striking pattern: the PLM classifier suffered a marked drop in Hit@1 for proteins shorter than 200 residues, falling to 0.56 compared with 0.69 for proteins in the 401–500 residue range (Table 4). DIAMOND, by contrast, maintained consistently high performance across the short-protein bins (Hit@1 ≈ 0.80 for 100 –400 residues) and only degraded for very long sequences, where multi-domain architecture complicates global alignment.

**Table 4.** Hit@1 for the ProteinBERT cosine-similarity model (PLM) and DIAMOND (DIA) across sequence-length bins.

| **Sequence Length** | **PLM Hit@1** | **DIA Hit@1** |
|---|---|---|
| [100, 200] | 0.55 | 0.78 |
| (200, 300] | 0.63 | 0.81 |
| (300, 400] | 0.67 | 0.80 |
| (400, 500] | 0.68 | 0.75 |
| (500, 600] | 0.68 | 0.71 |
| (600, 700] | 0.67 | 0.69 |
| (700, 800] | 0.67 | 0.66 |
| (800, 900] | 0.67 | 0.62 |
| (900, 1000] | 0.65 | 0.58 |
| (1000, 1022] | 0.59 | 0.56 |

This drop is not an artefact of training-set composition: proteins in the 100–300 residue range constitute the majority of the training data. The pattern therefore reflects a genuine limitation of the PLM embedding space for short sequences. When we restricted the evaluation to proteins longer than 500 residues, the PLM’s absolute Hit@1 improved, but it still underperformed DIAMOND overall. The result indicates that short proteins present a distinct challenge for PLM-based prediction that is not captured by sequence-identity stratification alone.

To further investigate this length effect, we examined ProteinBERT cosine similarity and DIAMOND sequence identity across sequence-length bins, both for all test proteins and for the twilight-zone subset (Fig. 1). ProteinBERT cosine similarity showed lower values for shorter proteins, whereas DIAMOND identity remained stable across lengths and declined only for the longest sequences. This suggests that sequence length may influence PLM similarity scores independently of the effect on function-prediction accuracy, and may therefore be an additional factor to consider when evaluating PLM-based methods.

**Figure 1.**
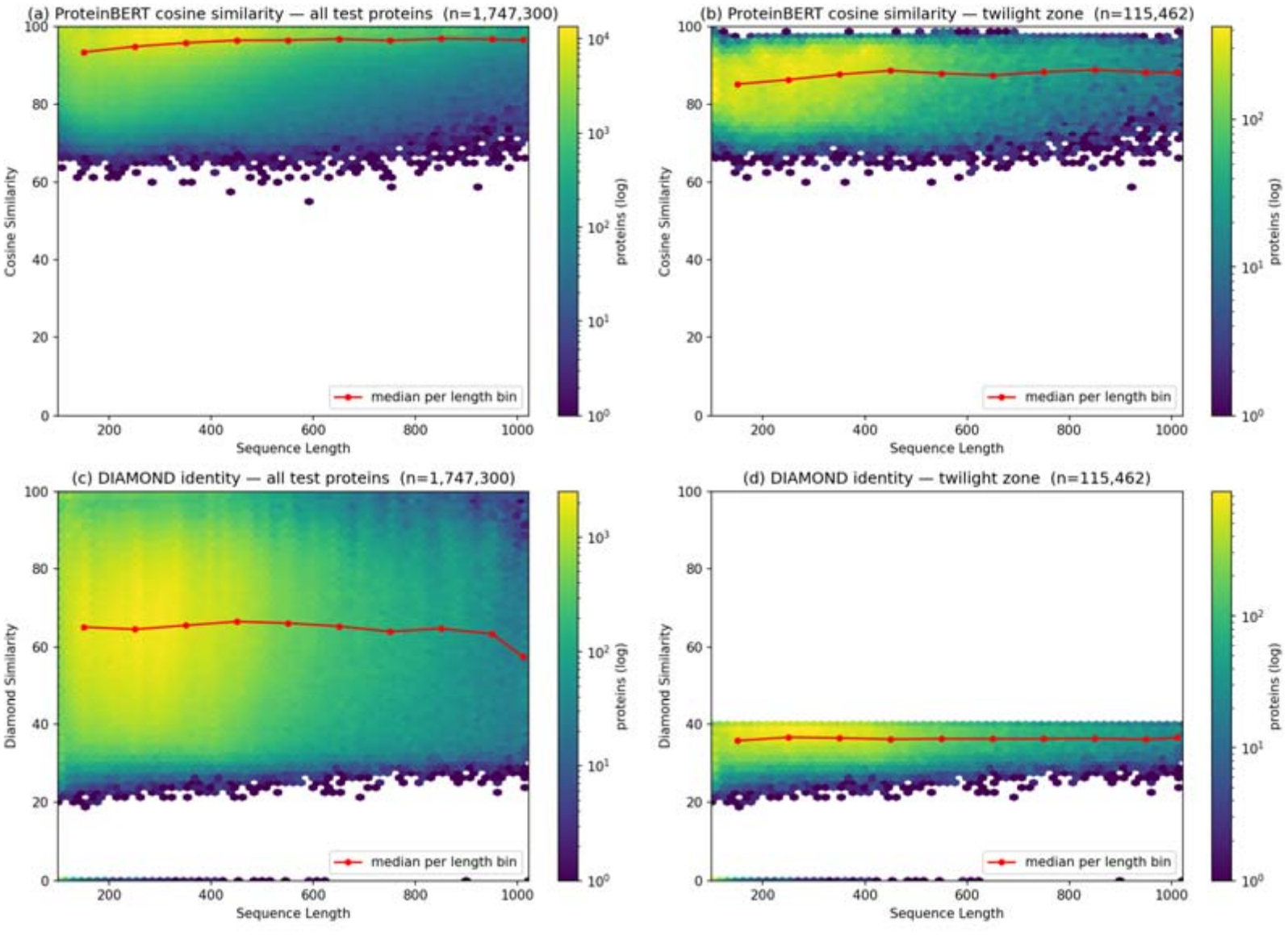
Sequence-length effects on ProteinBERT cosine similarity and DIAMOND sequence identity. Density plots of sequence length against the best (a, b) ProteinBERT cosine similarity and (c, d) DIAMOND sequence identity of each test protein to the training set, for (a, c) all test proteins and (b, d) twilight-zone proteins (maximum DIAMOND identity to the training set ≤ 40%). Proteins without a DIAMOND hit are plotted at 0% identity. Red lines mark the median within each 100-residue length bin. ProteinBERT cosine similarity tends to be lower for shorter proteins, whereas DIAMOND identity is comparatively stable across length bins.

## 4. Discussion

### 4.1 Multi-Label Bias and the Twilight Zone

The claim that PLMs “solve” the twilight-zone problem rests on studies that used multi-label GO annotation benchmarks and reported Fmax as the headline metric (Littmann et al., 2021; Zhu et al., 2022; Yuan et al., 2023; Boadu and Cheng, 2024). In these settings, a single protein can carry ten or more labels. Fmax is computed per protein, so a prediction that recovers only a subset of the true labels can still yield a respectable score because the denominator (the number of true labels) is large. A model that is merely mediocre at ranking candidates can therefore appear robust in the twilight zone if it consistently captures some of the many labels carried by multi-domain or multi-function proteins. The difficulty of low sequence identity is conflated with the label-density of the benchmark.

Our experiment removes this confounder by design. Using single-label COG families and Hit@k, we find that a simple embedding-based classifier underperforms DIAMOND at Hit@1 across all sequence-identity bins (Table 2), with the gap widest in the twilight zone. Previously reported twilight-zone advantage of PLM’s does not carry over to this controlled single-label setting. These results challenge the claim that PLM embeddings are inherently more robust than alignment-based methods at low sequence identity.

### 4.2 Data Leakage Is a Structural Problem

Pretraining leakage has been shown to inflate performance in protein thermostability prediction by 11.1% under naive splits (Hermann et al., 2024), and similar problems have been reported in protein–protein interaction prediction (Szymborski et al., 2026). Whether such leakage also inflates protein function prediction performance is particularly important, given claims that PLMs outperform alignment-based methods even in the twilight zone.

As an example, Alam and Kumar (2026) reported that ESM-2 outperformed alignment-based prediction as homology to the supervised training set decreased. However, nearly all their test proteins had close homologs in the UniRef50 pretraining proxy. Their benchmark therefore could not establish whether the apparent advantage reflected genuine generalisation or homology to proteins encountered during pretraining.

Our results provide a contrasting perspective. When test proteins had low similarity to both the supervised training set and the UniRef90 pretraining proxy, ProteinBERT underperformed DIAMOND in the twilight zone. Taken together, the two studies reveal a striking pattern: PLMs appear to retain an advantage over alignment-based methods when homology to the supervised training set is low but pretraining exposure remains high; when homology to the pretraining data is also low, this advantage disappears. This points to pretraining leakage as a major factor underlying the reported superiority of PLMs in low-homology regimes, rather than an inherent ability to generalise beyond the reach of alignment-based methods.

Both methods also performed worse on proteins with low identity to the pretraining proxy. Because DIAMOND has no pretraining stage, this parallel decline suggests that these proteins may be intrinsically more difficult to classify. However, this difficulty does not explain why ProteinBERT loses to DIAMOND in this regime. Instead, the results show that the PLM gains no compensating advantage when pretraining similarity is low.

The problem extends beyond any single benchmark. UniRef90 and UniProtKB are used both in PLM pretraining and in the construction of protein evaluation datasets (UniProt Consortium, 2025; Suzek et al., 2007). This structural overlap makes it difficult to distinguish genuine generalisation from the effects of prior exposure.

Our use of DIAMOND for both pretraining-similarity stratification and benchmarking may introduce bias. However, this potential bias would work against DIAMOND in our analysis, yet DIAMOND still outperforms ProteinBERT. The exception is the [0, 20] Ltrain bin, where DIAMOND has no training-set hit and therefore cannot make a prediction at all. However, 99% of proteins in this bin are similar to some sequences in L_pretrain_. These results reinforce the need to evaluate PLMs on test sets stratified by pretraining similarity, rather than inferring generalisation from low identity to the supervised training set alone.

### 4.3 The Short-Protein Blind Spot

Our analysis reveals an additional complication that is invisible to standard benchmarks: PLM-based classifiers struggle with shorter proteins in a way that alignment tools do not. This is biologically unexpected. Short proteins are typically single-domain and should therefore present fewer paralogy problems than long, multi-domain sequences. Indeed, the literature more commonly identifies long proteins as the difficult cases, owing to domain shuffling and context-length limitations in transformer architectures (Kummerfeld and Teichmann, 2009; Song et al., 2008; Martínez-Redondo et al., 2025).

The short-protein penalty we observe may stem from architectural features of the PLM. For example, ProteinBERT pads sequences to fixed matrix dimensions, and the padding vectors may act as noise that disproportionately affects short sequences. Alternatively, the global pooling of token embeddings that produces a fixed-length sequence representation may dilute functional signal when the sequence contains fewer residues.

Consistent with this finding, Ding (2026) reported reduced performance of ESM-2 and ESM-C on short peptides across several sequence-modelling tasks. The degradation also persisted for length-matched protein fragments, suggesting that limited sequence context may contribute to the effect. Our results extend this concern to downstream protein-function prediction.

Whatever the mechanism, the effect is large enough to matter. Shorter proteins are the most common class in standard databases, so a PLM-specific weakness on this majority subset represents a significant hidden liability. Aggregate metrics that do not stratify by length will simply average this failure into the overall score, making it impossible to tell whether poor performance stems from sequence identity, domain architecture, or an unrecognised short-sequence penalty.

### 4.4 What to Do Differently

We suggest four practical changes:

1. Use single-label settings, or at least report metrics that are not skewed by label count (e.g., treating each protein-label pair as a separate instance and compute global F1).
2. Always stratify by sequence identity to the pretraining corpus, not just to the training set.
3. Build independent test sets from databases with no UniProtKB overlap, if possible.
4. Stratify by sequence length. Short proteins represent a distinct challenge for PLM embeddings that is invisible to aggregate metrics and to sequence-identity stratification alone.

## 5. Conclusion

Claims that protein language models (PLMs) outperform alignment-based methods in the sequence-identity twilight zone require closer scrutiny. Our results show that, under a controlled single-label evaluation using Hit@k, a simple ProteinBERT embedding-based classifier underperforms DIAMOND across sequence-identity strata, with the gap particularly pronounced in the twilight zone. This contrasts with reports of PLM superiority based on multi-label benchmarks and raises questions about whether those results reflect genuine generalisation or are partly influenced by evaluation design.

Our analysis of pretraining similarity further challenges the interpretation of PLM performance as evidence of generalisation beyond sequence alignment. In the twilight zone, ProteinBERT does not recover an advantage over DIAMOND when test proteins have low similarity to both the supervised training set and the pretraining proxy. Considered alongside previous findings in which PLMs retain an advantage despite low similarity to the supervised training set, this pattern implicates pretraining exposure as a potentially important contributor to their reported superiority. Although our results do not establish causation across different studies and evaluation protocols, they show why low identity to the supervised training set alone is insufficient to demonstrate generalisation beyond pretraining data.

We also identify a length-related limitation. In particular, ProteinBERT-based classification performance declines for short proteins, whereas DIAMOND does not show the same pattern. This finding adds sequence length to the factors that should be considered when evaluating PLM-based function prediction.

Taken together, these results call for protein-function benchmarks that control label structure, distinguish similarity to supervised training data from similarity to pretraining data, and examine performance across sequence lengths. Until such evaluations become standard, claims that PLMs have surpassed alignment-based methods—particularly for proteins in the twilight zone—remain insufficiently established.

## Acknowledgements

The author used GitHub Copilot’s code completion feature (underlying model versions unknown; accessed between August 2025 and May 2026) to assist with implementation. Claude Fable 5.1 (Anthropic) was subsequently used to identify and fix coding errors, refactor the code, and reorganize and package it into a GitHub repository to facilitate review. The author reviewed all code and takes full responsibility for its correctness.

## Data and Code Availability

The analysis code is available at: https://github.com/h-b-k-nishi/plm-cog-reeval/tree/main.

